# CMflash: a faster reimplementation of CMfinder for RNA structural motif discovery

**DOI:** 10.64898/2026.12.30.777523

**Authors:** Tsukasa Fukunaga

## Abstract

**Summary:** Discovering structural motifs in RNA sequences is an effective approach to identifying previously unknown functional RNAs. CMfinder is widely used for this purpose, but its high computational cost limits large-scale searches. In this study, I developed CMflash, a faster C++ reimplementation of CMfinder, with AI assistance. In single-threaded comparisons with CMfinder, CMflash achieved overall speedups of 41.0-fold on the Rfam benchmark and 151.3-fold on the cyanobacterial benchmark. The two tools achieved comparable motif detection accuracy on the Rfam benchmark.

**Availability and implementation:** CMflash is freely available at https://github.com/FukunagaLab/CMflash. Version 1.0 and both benchmark datasets are archived on Zenodo at https://doi.org/10.5281/zenodo.25764917.

## Introduction

RNA secondary structure influences various aspects of gene expression, including splicing and RNA stability (Cao et al., 2024). Conserved RNA structural motifs can therefore provide clues to the identification of functional RNAs and regulatory elements. For example, the GEMM motif was discovered through comparative genomics in bacteria (Weinberg et al., 2007) and was later identified as the aptamer domain of a riboswitch that senses the second messenger c-di-GMP (Sudarsan et al., 2008). The plant 45ABC motif was also found through comparative genomics (Sack et al., 2025) and was subsequently shown to regulate the expression of RBP45 genes in *Arabidopsis thaliana* (Reinhardt et al., 2026).

Several tools have been developed to identify structural motifs in unaligned RNA sequences, including RNApromo (Rabani et al., 2008), RNAmine (Hamada et al., 2006), and CMfinder (Yao et al., 2006). Among these tools, CMfinder has been particularly successful in comparative genomics. For example, both the GEMM and 45ABC motifs described above were identified using CMfinder. In a previous benchmark, CMfinder achieved higher prediction accuracy than RNApromo and RNAmine (Achar and Sætrom, 2015). In recent years, CMfinder has been used to search for candidate riboswitches in 50 bacterial genomes (Narunsky et al., 2024) and to detect conserved RNA structures in 202 cyanobacterial genomes (Geissler et al., 2026).

However, CMfinder requires considerable computation time on large datasets (Will et al., 2013). For example, Geissler et al. (2026) restricted the scope of their search partly to reduce computational costs. In addition, complex library dependencies and redundant code make CMfinder difficult to maintain and update. Recently, researchers have shown that AI-assisted optimization can accelerate scientific software (Poličar et al., 2026). For example, RustQC, developed with AI assistance, combines the functionality of several RNA-seq quality control tools in a single executable (Li et al., 2026). On a human RNA-seq dataset, RustQC was over 60 times as fast as the original tools run sequentially. To accelerate large-scale searches for conserved RNA structural motifs, I developed CMflash, a C++ reimplementation of CMfinder, with AI assistance.

## Methods

### Methods overview

CMflash retains the four-step procedure of CMfinder but incorporates several optimizations to improve computational efficiency. The four steps are (1) candidate generation, (2) candidate selection, (3) initial alignment construction, and (4) motif refinement. In the first step, CMflash uses minimum free energy calculations in the ViennaRNA package (Lorenz et al., 2011) to identify candidate subsequences with locally stable secondary structures containing one or two hairpin loops. In the second step, CMflash compares candidates from different sequences using tree alignment and selects a subset of the candidates as seeds based on the similarity scores. For each seed, CMflash selects the best qualifying match from each other sequence. In the third step, CMflash constructs an initial multiple sequence alignment of each seed and its selected matches. In the final step, CMflash builds a covariance model (CM) from the initial alignment and refines the model using an expectation–maximization (EM) algorithm. In the E-step, CMflash uses Infernal (Nawrocki and Eddy, 2013) to search the input sequences for motif occurrences using the current CM and constructs a multiple sequence alignment. The M-step infers a consensus secondary structure from the updated alignment and rebuilds the CM. Further details are provided in the Supplementary Material.

I used OpenAI’s GPT-6 Astra, GPT-6.2 Astra, and GPT-6.3 Astra to draft a C++ implementation with simpler dependencies and fewer command-line options. After more than 10 rounds of code review and revision, I rewrote the implementation. I then optimized CMflash with the assistance of GPT Astra over hundreds of iterations. I made the final decisions on which changes to adopt and how to implement them.

### Optimization techniques

I focused primarily on accelerating candidate selection, the most time-consuming step in CMfinder. One reason is that the number of candidate pairs to be compared can grow quadratically with the number of input sequences. The main optimizations are outlined below and described in detail in the Supplementary Material.

During candidate selection, CMflash skips traceback when only the tree alignment score is needed. In addition, to reduce the number of tree alignments, CMflash first lists the node labels of each candidate tree in postorder and aligns the resulting sequences. The optimal sequence alignment score provides an upper bound on the tree alignment score. CMflash thus skips the tree alignment if each candidate already has a match in the other sequence with a score above this bound. For the remaining pairs of two-hairpin candidates, CMflash computes an additional upper bound by aligning the node labels in preorder and uses the smaller of the two bounds.

In single-hairpin structures, all base pairs are nested, whereas in two-hairpin structures, the nesting of base pairs can branch only once. CMflash exploits these structural constraints to compute exact tree alignment scores using a separate dynamic programming algorithm for each case. CMflash uses single instruction, multiple data (SIMD) operations to update multiple dynamic programming cells in parallel. CMflash also uses OpenMP to parallelize candidate generation, comparisons of input sequence pairs, seed scoring, and the refinement of independent motifs.

### Datasets

To evaluate motif detection accuracy, I used SEED alignments from Rfam 15.1 (Ontiveros-Palacios et al., 2025). After removing gaps, duplicate sequences, and sequences with ambiguous nucleotides, I selected families with 20–500 sequences of 30–150 nt each, and a mean pairwise sequence identity of 40–80%. In addition, I selected families with a pseudoknot-free consensus secondary structure with at least three base pairs and one or two hairpin loops. I mapped the consensus structure onto each sequence to define the reference base pairs. Each mapped structure had to contain at least one base pair and span at most 99 nt. To reduce redundancy, I kept the eligible family with the most sequences in each Rfam clan and all eligible families without a clan assignment. Finally, the resulting dataset comprised 230 families and 16,117 sequences.

To evaluate motif detection in longer sequences, I added a total of 200 nt of flanking sequence to the 5′ and 3′ ends of each SEED sequence. When I could find the genomic locus of a SEED sequence, I used the adjacent sequences as flanks. I divided the 200 nt between the 5′ and 3′ flanks to maximize the number of nucleotides obtained from adjacent genomic regions. If multiple splits achieved this maximum, I selected one at random. When a genomic flank was shorter than its assigned length, I added a shuffled sequence that had the same dinucleotide frequencies as a segment sampled from a genomic flank. I also used the same procedure to generate flanking sequences when I could not find the genomic locus of a SEED sequence. Overall, 64.2% of the added nucleotides came directly from genomic sequences.

For the large-scale benchmark, I used intergenic sequences flanking orthologous genes in 202 cyanobacterial genomes (Geissler et al., 2026). I removed gaps from the 1,815 publicly available alignments and excluded sequences containing ambiguous nucleotides. After filtering, I retained sequence sets representing at least 200 distinct genomes. The final benchmark comprised 14 sequence sets, each containing 292–958 sequences.

### Benchmarking

I compared CMflash with CMfinder 0.4.1.18 on an Intel Xeon 6966P-C processor using one thread per tool. For both tools, I set the maximum number of candidates to 20 per sequence per hairpin class and the minimum candidate length to 30 nt. For CMfinder, I used `-c 20` and `-minspan2 30`. I measured the elapsed time and peak resident set size (RSS) for each run with GNU time. I excluded post hoc motif scoring from the timing measurements.

For each Rfam family, I ranked the motifs predicted by each tool using CMfinder’s implementation of the composite score (Yao et al., 2007). For each motif, I counted true positives, false positives, and false negatives by comparing the predicted base pairs with the Rfam reference. I then summed each count across all sequences in the family and calculated the base-pair F1 score from these totals. I recorded the F1 score for the top-ranked motif and the highest F1 score among the five top-ranked motifs. If fewer than five motifs were predicted, I used all available motifs for the latter measure. I averaged each measure across the 230 families.

## Results and Discussion

I first compared elapsed time and peak memory usage on the Rfam benchmark. Single-threaded CMflash was faster than CMfinder on all 230 families, with a median per-family speedup of 16.37-fold. The summed elapsed times were 0.97 h for CMflash and 39.61 h for CMfinder, corresponding to a 41.0-fold overall speedup (Table 1). Speedup was positively correlated with the number of input sequences after accounting for mean sequence length (partial *r* = 0.855, Fig. 1A). In contrast, mean sequence length showed only a weak negative correlation with speedup after accounting for sequence count (partial *r* = *−*0.167, Fig. S1A). CMflash had a lower peak RSS in 217 of the 230 families, and the relative reduction in peak RSS was greater for families with fewer sequences (Fig. S1B). The maximum peak RSS was approximately 35% lower for CMflash than for CMfinder (145 vs. 222 MiB, Table 1).

**Figure 1.**
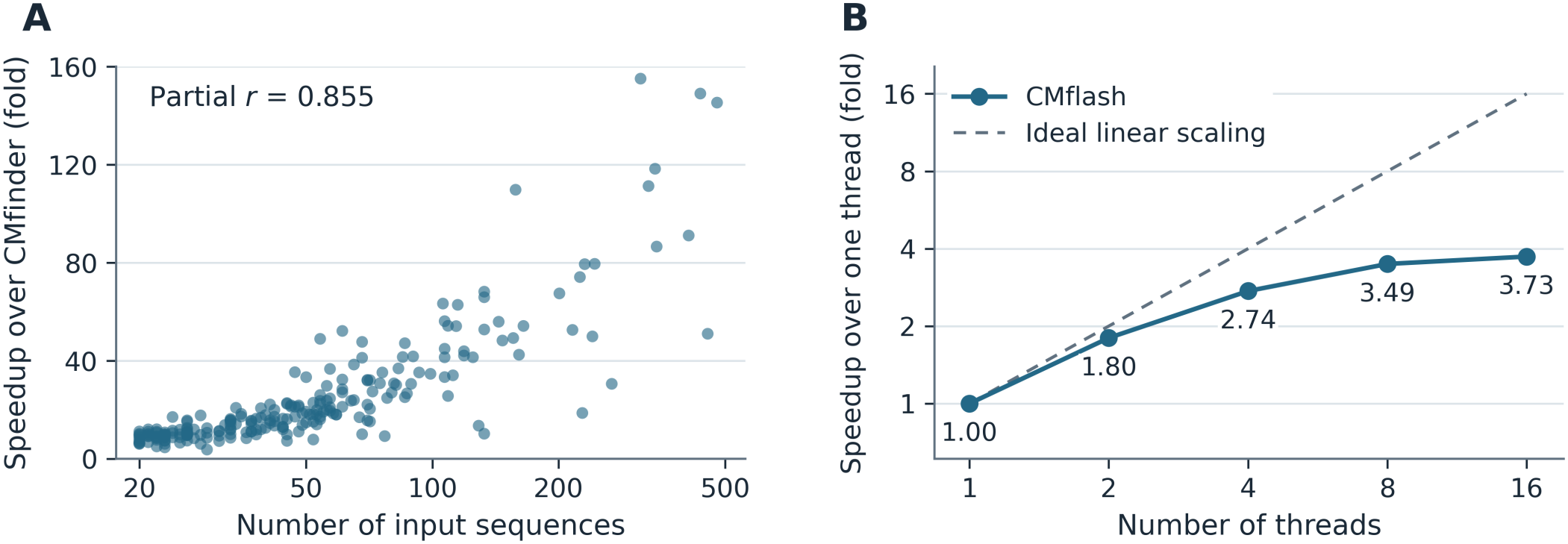
Runtime speedup of CMflash on 230 Rfam families. (A) Speedup of single-threaded CMflash over CMfinder for each family. The x-axis is logarithmic. The partial correlation controls for mean sequence length. (B) Speedup of multithreaded CMflash relative to single-threaded CMflash. Both axes are logarithmic. The dashed line shows ideal linear scaling.

**Table 1.**
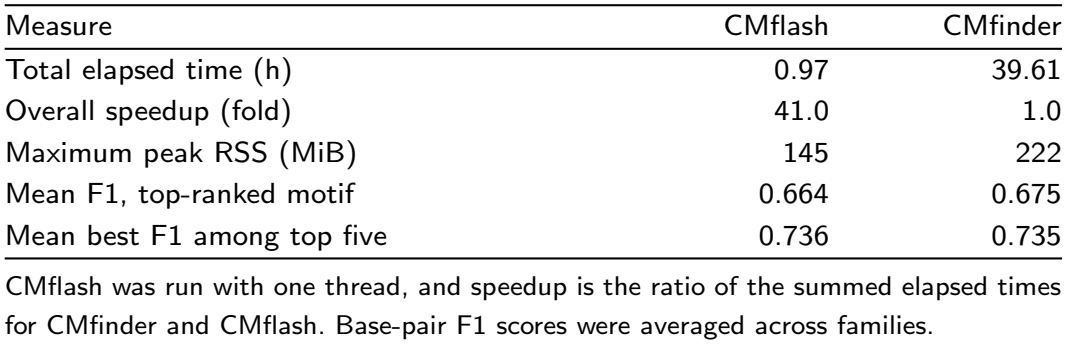
Benchmark results on 230 Rfam families.

| Measure | CMflash | CMfinder |
|---|---|---|
| Total elapsed time (h) | 0.97 | 39.61 |
| Overall speedup (fold) | 41.0 | 1.0 |
| Maximum peak RSS (MiB) | 145 | 222 |
| Mean F1, top-ranked motif | 0.664 | 0.675 |
| Mean best F1 among top five | 0.736 | 0.735 |

CMflash was run with one thread, and speedup is the ratio of the summed elapsed times for CMfinder and CMflash. Base-pair F1 scores were averaged across families.

I next evaluated how multithreading affected CMflash runtime on the same Rfam benchmark. Using 2, 4, 8, and 16 threads gave speedups of 1.80-, 2.74-, 3.49-, and 3.73-fold, respectively, relative to one thread (Fig. 1B). The summed elapsed time decreased from 0.97 h with one thread to 0.26 h with 16 threads. The gains diminished at higher thread counts.

Across the 230 families, the mean base-pair F1 score of the top-ranked motif was slightly lower for CMflash than for CMfinder (0.664 vs. 0.675, Table 1). However, the mean best F1 score among the five highest-ranked motifs was nearly identical for the two tools (0.736 vs. 0.735). Overall, the two tools showed comparable motif detection accuracy.

I then compared the two tools on 14 cyanobacterial sequence sets. CMflash was faster than CMfinder on all 14 sets. The total elapsed times were 0.31 h for CMflash and 46.50 h for CMfinder, corresponding to a 151.3-fold overall speedup (Table 2). The maximum peak RSS was 328 MiB for CMflash and 690 MiB for CMfinder.

**Table 2.**
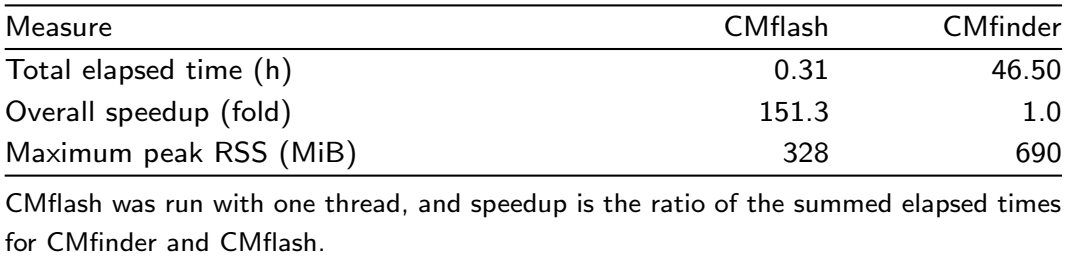
Benchmark results on 14 cyanobacterial sequence sets.

| Measure | CMflash | CMfinder |
|---|---|---|
| Total elapsed time (h) | 0.31 | 46.50 |
| Overall speedup (fold) | 151.3 | 1.0 |
| Maximum peak RSS (MiB) | 328 | 690 |

CMflash was run with one thread, and speedup is the ratio of the summed elapsed times for CMfinder and CMflash.

The cyanobacterial sets contained a median of 549 sequences, compared with 45 per Rfam family. Together with the trend in Fig. 1A, the 151.3-fold speedup suggests that CMflash is particularly effective for sets containing hundreds of sequences. Faster candidate selection may contribute to this trend because the number of possible sequence pairs grows quadratically with sequence count.

In conclusion, I developed CMflash by reimplementing and optimizing CMfinder in C++. In single-threaded benchmarks, CMflash achieved overall speedups of 41.0-fold on the Rfam benchmark and 151.3-fold on the cyanobacterial benchmark while maintaining comparable motif detection accuracy on the Rfam benchmark. The shorter runtime enables larger comparative searches for conserved RNA structural motifs and may facilitate the discovery of previously unknown functional RNAs. In future work, I plan to extend CMflash to detect motifs containing pseudoknots.

## Data availability

The CMflash source code and both benchmark datasets are available at https://github.com/FukunagaLab/CMflash and https://doi.org/10.5281/zenodo.25764917.

## Author contributions statement

Tsukasa Fukunaga conceived the study, developed the software, performed the analyses, and wrote the manuscript.

## Acknowledgments

Computations in this research were performed using the supercomputing resource at Human Genome Center, the Institute of Medical Science, the University of Tokyo. I used OpenAI’s GPT-6/6.2/6.3 for assistance with coding and with revising the manuscript.

