## Supplementary Materials for "CMflash: a faster reimplementation of CMfinder for RNA structural motif discovery"


Tsukasa Fukunaga


#### Supplementary Figure

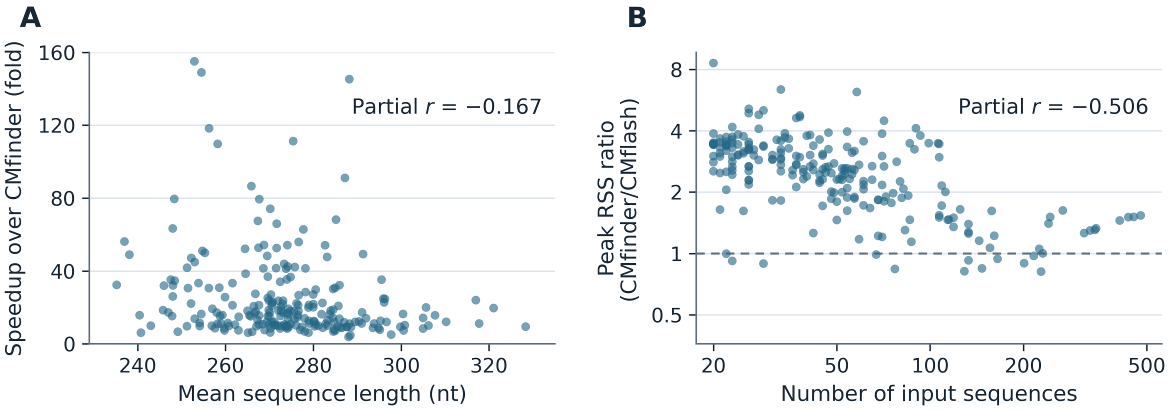



Figure S1: Runtime and memory usage of CMflash on 230 Rfam families. **(A)** Speedup of single-threaded CMflash over CMfinder as a function of mean sequence length. The partial correlation controls for the number of input sequences. **(B)** Ratio of peak RSS of CMfinder to that of single-threaded CMflash. Both axes are logarithmic. The dashed line indicates equal memory usage. The partial correlation controls for mean sequence length.

### Supplementary Text

### S1 Overview of the CMflash algorithm

CMflash detects local secondary structure motifs from a set of unaligned RNA sequences. Following the procedure of CMfinder [1], CMflash consists of four steps: candidate generation, candidate selection, initial alignment construction, and motif refinement.

CMfinder uses a large number of hyperparameters. In developing CMflash, I removed many of them after confirming that doing so had little effect on motif detection accuracy. Two of the remaining hyperparameters can be specified via the command-line options `-c` and `-n`. In the following subsections, I describe each step of the algorithm and list the corresponding hyperparameters. For hyperparameters shared with CMfinder, I used the same values unless otherwise noted.

#### S1.1 Candidate generation

**Table S1. Hyperparameters for candidate generation**

| Symbol | Definition | Default |
| --- | --- | ---: |
| $L_{\min}$ | Minimum interval length | 30 nt |
| $L_{\max}$ | Exclusive upper bound on interval length | 100 nt |
| $E_{\max}$ | Maximum interval free energy | 0 kcal/mol |
| $r$ | Maximum shift in the local minimum | 3 nt |
| $\rho$ | Maximum relative endpoint difference | 0.15 |
| $C_{\max}$ | Maximum number of candidates per sequence for each $h$ (`-c`) | 20 |

Let $h$ denote the number of hairpin loops. CMflash searches for structural motifs with one hairpin ($h = 1$) and two hairpins ($h = 2$). CMflash examines intervals of length $L$ satisfying $L_{\min} \leq L < L_{\max}$. Here, $L$ is the length before trimming unpaired nucleotides from either end. CMflash also performs candidate selection and initial alignment separately for each value of $h$.

**Settings for minimum free energy (MFE) structure prediction**

| Item | Setting |
| --- | --- |
| Library and energy model | ViennaRNA RNAlib 2.7.2, Turner 1999[2] |
| Temperature and options | $37\,^{\circ}\mathrm{C}$, `noLP=1`, `dangles=1` |

##### S1.1.1 Identifying locally stable structures

For each input sequence, CMflash calculates the minimum free energies of individual intervals using ViennaRNA [5]. The resulting dynamic programming (DP) tables contain the energies of individual interval sequences, and CMflash identifies locally stable structures based on these energies.

Let $E_{\text{pair}}$ denote the MFE of an interval whose endpoints form a base pair, and let $E_{\text{ML}}$ denote its MFE when the interval forms part of a multiloop. For $h = 1$, CMflash considers the paired state of intervals with $E_{\text{pair}} \leq E_{\text{max}}$. For $h = 2$, the two hairpins may occur side by side or be enclosed by a common stem. To allow for both arrangements, CMflash first selects intervals with $E_{\text{ML}} \leq E_{\text{max}}$ and then chooses the state with the lower of $E_{\text{pair}}$ and $E_{\text{ML}}$. In a tie, it chooses the paired state.

CMflash aims to identify locally stable structures while excluding flanking nucleotides that do not contribute to their stability. To this end, CMflash extends or shortens each interval by moving one or both endpoints by up to $r$ nucleotides each and compares the resulting free energies in the selected state. CMflash discards the original interval if any extension lowers the free energy or if any shortening yields the same or lower free energy.

##### S1.1.2 Filtering intervals and extracting candidate structures

Overlapping intervals may represent the same local secondary structure. To reduce redundancy, CMflash examines intervals in ascending order of free energy per nucleotide. CMflash discards the current interval $[i, j]$ of length $L$ if any previously examined interval $[i', j']$ of length $L'$ satisfies

$$d \leq \rho \min(L, L'),$$

where $d = \max(|i - i'|, |j - j'|)$ is the maximum difference between corresponding endpoints.

For each interval that passes the redundancy check, CMflash reconstructs the secondary structure by traceback. If the resulting structure does not contain exactly $h$ hairpin loops, CMflash discards the interval. Otherwise, CMflash trims unpaired nucleotides from both ends of the interval. The resulting candidate consists of the trimmed subsequence, its secondary structure, and its start and end positions in the input sequence.

For each input sequence and each $h$, CMflash examines intervals until it has collected $C_{\text{max}}$ candidates or has reached the end of the list. The value of $C_{\text{max}}$ can be specified using the command-line option `-c`. Although the default value of $C_{\text{max}}$ differs between CMflash and CMfinder, I used the same value for both programs in all benchmarking experiments.

#### S1.2 Candidate selection

**Table S2. Hyperparameters for candidate selection**

| Symbol | Definition | Default |
| --- | --- | ---: |
| $\delta$ | Maximum relative difference in candidate length | 0.30 |
| $\tau$ | Score threshold for matching and seed selection | 0.2 |
| $M_{\text{max}}$ | Maximum number of initial motifs for each $h$ (`-n`) | 5 |

In this step, CMflash constructs an initial motif, defined as a set of candidates with at most one candidate per input sequence. Each initial motif consists of a seed sequence and its best qualifying match, if any, in each of the other input sequences. This procedure is performed separately for $h = 1$ and $h = 2$.

##### S1.2.1 Tree representation and tree alignment

CMflash compares candidate RNA secondary structures using tree alignment. Each pseudoknot-free RNA secondary structure is represented as a rooted ordered tree. Each unpaired nucleotide and each base pair are represented by a leaf node and an internal node, respectively. The children of a base-pair node are the base pairs and unpaired nucleotides directly enclosed by that base pair. The children are ordered from $5'$ to $3'$ along the RNA sequence. A virtual root is introduced whose children are the outermost base pairs and the unpaired nucleotides that are not enclosed by any base pair. Each node, except the virtual root, stores the corresponding nucleotides and sequence positions.

In tree alignment, I seek a one-to-one mapping between subsets of nodes in two trees that preserves both ancestor–descendant relationships and the left-to-right order of nodes. Only nodes of the same type (base pairs or unpaired nucleotides) can be matched in an optimal alignment. Let $x_i$ and $y_j$ denote the labels of nodes $i$ and $j$ in the first and second trees, respectively. The substitution score for matching these nodes is denoted by $\sigma(x_i, y_j)$. I denote a gap by $\emptyset$. The scores $\sigma(x_i, \emptyset)$ and $\sigma(\emptyset, y_j)$ are the gap scores for a deletion and an insertion, respectively. The objective is to maximize the sum of substitution and gap scores. CMflash uses the same substitution and gap scores as CMfinder. The substitution scores are derived from the RIBOSUM85–60 matrices used in RSEARCH [3].

CMfinder uses the Zhang–Shasha algorithm [4] to compute optimal tree alignments. This algorithm uses dynamic programming to calculate optimal alignment scores for pairs of subtrees and forests. CMflash uses the same algorithm for initial alignment construction and specialized algorithms for candidate selection.

##### S1.2.2 Identification of the best matches

Let $\ell_a$ and $\ell_b$ denote the lengths of candidates $a$ and $b$, respectively. CMflash excludes candidate pairs satisfying $|\ell_a - \ell_b| > \delta \min(\ell_a, \ell_b)$.

To reduce the effect of candidate length, CMflash normalizes the tree alignment score $S_{\text{tree}}(a, b)$ as follows.

$$s(a, b) = \frac{S_{\text{tree}}(a, b)}{\sqrt{\ell_a \ell_b}}.$$

For each candidate $a$, CMflash identifies the candidate $b$ that maximizes $s(a, b)$ in each of the other sequences. CMflash retains the match only if $s(a, b) \geq \tau$.

##### S1.2.3 Selection of a seed sequence

Based on the normalized tree alignment scores, CMflash selects a candidate that is similar to candidates in many other sequences as a seed sequence.

To avoid repeatedly selecting the same regions for different motifs, CMflash adjusts these scores according to the overlap with previously selected motifs. Let $b_k$ denote the best match retained for candidate $a$ in sequence $k$, and let $o_k$ denote the maximum overlap between $b_k$ and any previously selected candidate in sequence $k$ for the same $h$. CMflash calculates the adjusted score as

$$s'(a, b_k) = s(a, b_k) \left(1 - \frac{o_k}{\ell_{b_k}}\right).$$

Let $N$ denote the number of input sequences and $i$ the index of the sequence containing candidate $a$. For $N \geq 2$, CMflash calculates the seed score of $a$ as

$$S_{\text{seed}}(a) = \frac{1}{N-1} \sum_{k \neq i} q_k(a), \qquad q_k(a) = \begin{cases} s'(a, b_k) & \text{if } b_k \text{ exists and } s'(a, b_k) \geq \tau, \\ 0 & \text{otherwise.} \end{cases}$$

CMflash selects the candidate with the highest seed score as the seed sequence. If the highest score is below $\tau$, CMflash terminates candidate selection for the current $h$.

##### S1.2.4 Construction of an initial motif

After selecting a seed sequence, CMflash constructs an initial motif from the seed and all its retained best matches. The overlap adjustment affects only seed selection. A retained match is included even if its adjusted score is below $\tau$.

CMflash excludes all candidates in the initial motif from subsequent seed selection. These candidates can still serve as matches for other seeds. CMflash recalculates the seed scores of the remaining candidates using the same best matches and the updated overlaps.

CMflash repeats this procedure to obtain up to $M_{\text{max}}$ initial motifs for each $h$. The value of $M_{\text{max}}$ can be specified using the command-line option `-n`.

#### S1.3 Initial alignment construction

In this step, CMflash first performs tree alignments between the seed sequence and the selected candidates, and determines the node correspondences by traceback. When two nodes representing base pairs are aligned, CMflash matches their $5'$ nucleotides to each other and their $3'$ nucleotides to each other.

CMflash assigns one column to each nucleotide in the seed and places the corresponding nucleotides of the other candidates in that column. Unmatched nucleotides are inserted immediately before the next matched nucleotide. At each insertion site, CMflash allocates enough columns for the longest insertion among candidates. CMflash right-aligns insertions preceding a matched nucleotide and left-aligns trailing insertions at the end of the alignment. The remaining positions are filled with gaps.

#### S1.4 Motif refinement using covariance models

**Table S3. Hyperparameters for motif refinement**

| Symbol | Definition | Default |
| --- | --- | --- |
| *E-step* | | |
| $T$ | Fixed search threshold in Infernal | 9.98 bits |
| $\pi$ | Prior probability of motif occurrence | $10^{-5}$ |
| $w_{\min}$ | Minimum hit weight for refinement and output | 0.01 |
| *M-step* | | |
| $c$ | Score conversion factor (units per bit) | 100 |
| $\omega$ | Weight of the thermodynamic score | 0.5 |
| $\gamma$ | Maximum weighted gap fraction in a consensus column | 0.60 |
| $d_{\min}$ | Minimum number of columns between paired columns | 3 |
| $m_{\min}$ | Minimum number of base pairs per helix | 2 |
| $\eta$ | Helix initiation penalty | 100 |
| *Stopping criteria* | | |
| $\varepsilon$ | Convergence threshold for relative improvement | 0.02 |

##### S1.4.1 Refinement procedure

The initial alignment contains only the candidates selected in Section S1.2. Consequently, some motif occurrences may be missing, and the boundaries of the selected candidates may be inaccurate. To address these issues, CMflash refines initial motifs using the expectation–maximization (EM) algorithm.

In the first M-step, CMflash infers a consensus secondary structure from the initial alignment and constructs a covariance model (CM). In the subsequent E-step, CMflash searches each input sequence for motif occurrences using the current CM. If refinement continues, CMflash constructs a weighted multiple sequence alignment from the retained hits. In the next M-step, CMflash updates the consensus secondary structure and rebuilds the CM using the updated alignment. CMflash repeats the E-step and M-step until one of the stopping criteria is met. CMflash uses Infernal for CM construction and sequence searches [7].

##### S1.4.2 E-step: Motif search and alignment update

In the E-step, CMflash searches each input sequence for motif occurrences using Infernal in glocal mode, which aligns the entire CM to a subsequence of the input sequence. CMflash sets the reporting threshold in Infernal to $T$ bits. Within each input sequence, Infernal processes hits in descending order of bit score and removes any hit that overlaps a previously retained hit.

CMflash assigns higher weights to hits with higher bit scores. Let $b_h$ denote the bit score of hit $h$ and let $\pi$ denote the prior probability of motif occurrence. CMflash calculates the weight $w_h$ of each hit as follows.

$$w_h = \left(1 + \frac{1-\pi}{\pi} 2^{-b_h}\right)^{-1}.$$

CMflash retains all hits with $w_h \geq w_{\min}$. Let $\mathcal{H}$ denote the set of retained hits. CMflash calculates the motif score $Q$ as

$$Q = \sum_{h \in \mathcal{H}} w_h b_h.$$

If refinement continues, CMflash constructs a multiple sequence alignment in which each retained hit $h$ constitutes one row with weight $w_h$. This alignment may contain multiple hits from the same input sequence. Whenever $Q$ exceeds all previous motif scores, CMflash saves a separate output alignment containing only the highest-scoring retained hit from each input sequence with at least one such hit.

##### S1.4.3 M-step: Consensus secondary structure estimation and CM update

In the M-step, CMflash infers a consensus secondary structure from the current multiple sequence alignment and rebuilds the CM. To identify base pairs, CMflash combines base-pairing probabilities for individual sequences with nucleotide covariation across sequences.

###### Base-pairing probabilities

CMflash removes gaps and calculates base-pairing probabilities using ViennaRNA[5]. CMflash then maps the resulting probabilities to the alignment columns. Let $p_{ij}^{(h)}$ denote the probability that the nucleotides in columns $i$ and $j$ form a base pair in row $h$. If either column contains a gap, $p_{ij}^{(h)} = 0$.

Let $H_{PF}$ denote the set of rows for which base-pairing probabilities were calculated. CMflash calculates the weighted mean base-pairing probability $\bar{p}_{ij}$ and the unpaired probability $u_i$ of column $i$ as follows.

$$\bar{p}_{ij} = \frac{\sum_{h \in H_{PF}} w_h p_{ij}^{(h)}}{\sum_{h \in H_{PF}} w_h}, \qquad u_i = 1 - \sum_{k \neq i} \bar{p}_{ik}.$$

Here, $w_h$ is the weight assigned to row $h$ in the E-step. In the first M-step, CMflash uses $w_h = 1$ for all rows.

To evaluate the thermodynamic preference for base pairing, CMflash compares the probability that columns $i$ and $j$ form a base pair with the probability that both columns are independently unpaired. For $\bar{p}_{ij} > 0$, CMflash calculates the thermodynamic score $g_{ij}$ as follows.

$$g_{ij} = \omega c \log_2 \frac{\bar{p}_{ij}}{u_i u_j}.$$

Here, $\omega$ is the weight of the thermodynamic score, and $c$ is the score conversion factor.

###### Nucleotide covariation

Compensatory substitutions can preserve base pairing across sequences. To quantify nucleotide covariation, CMflash calculates the mutual information between the two alignment columns.

For each pair of columns $i$ and $j$, CMflash considers only rows containing no gaps in either column. Let $W_{ij}$ denote the sum of the weights $w_h$ of these rows and $R$ denote the total number of rows. CMflash calculates the joint frequency $f_{ij}(a, b)$ by summing the weights $w_h$ of rows containing nucleotide $a$ in column $i$ and nucleotide $b$ in column $j$ and dividing the sum by $W_{ij}$. The marginal frequencies $f_i(a)$ and $f_j(b)$ are calculated similarly using the same set of rows.

CMflash calculates the base-pair score $v_{ij}$ as follows.

$$v_{ij} = g_{ij} + c\frac{W_{ij}}{R} \sum_{\substack{a,b \\ f_{ij}(a,b)>0}} f_{ij}(a,b) \log_2 \frac{f_{ij}(a,b)}{f_i(a)f_j(b)}.$$

The factor $W_{ij}/R$ reduces the contribution of mutual information when many rows contain gaps in either column or when the weights of the remaining rows are small. If $\bar{p}_{ij} = 0$ or $g_{ij} < 0$, CMflash sets $v_{ij} = 0$ without calculating the mutual information.

#### Inferring the consensus secondary structure

CMflash infers the consensus secondary structure based on the base-pair scores $v_{ij}$. CMflash first excludes alignment columns containing a large fraction of gaps. For each column, CMflash divides the sum of the weights of rows with a gap in that column by the total weight of all rows. A column is classified as a consensus column if its weighted gap fraction does not exceed $\gamma$.

CMflash considers only pairs of consensus columns with positive base-pair scores. To avoid predicting many short helices, a penalty $\eta$ is imposed for initiating each helix. CMflash then searches for a pseudoknot-free secondary structure that maximizes the sum of the base-pair scores minus the sum of the helix initiation penalties. Each helix must contain at least $m_{\min}$ base pairs.

CMflash solves this optimization problem using DP. To distinguish between the initiation and extension of a helix, CMflash uses two DP tables, $V$ and $P$. Let $V_{ij}$ denote the optimal score for the interval $[i, j]$ without isolated base pairs. Let $P_{ij}$ denote the optimal score for the same interval when its leftmost and rightmost consensus columns form a base pair. Unlike $V_{ij}$, $P_{ij}$ allows the helix to consist of a single base pair.

Two paired columns must be separated by at least $d_{\min}$ columns. Therefore, CMflash initializes the DP tables as follows for $j - i \leq d_{\min}$.

$$V_{ij} = 0, \qquad P_{ij} = -\infty.$$

CMflash then fills the DP tables. If either endpoint is not a consensus column, CMflash skips that column and copies the scores from the corresponding shorter interval. If both endpoints are not consensus columns, CMflash skips the right endpoint first. If both endpoints are consensus columns and $v_{ij} > 0$, CMflash considers two possibilities for forming a base pair between columns $i$ and $j$: extending an existing helix or initiating a new helix. Because the penalty $\eta$ is imposed only when initiating a new helix, the recurrence for $P_{ij}$ is given by

$$P_{ij} = v_{ij} + \max\left\{P_{i+1,j-1}, V_{i+1,j-1} - \eta\right\}.$$

If both endpoints are consensus columns and $v_{ij} \leq 0$, CMflash sets $P_{ij} = -\infty$.

To calculate $V_{ij}$, CMflash considers four possibilities: leaving column $j$ unpaired, leaving column $i$ unpaired, dividing the interval into two subintervals, and extending an existing helix by forming a base pair between columns $i$ and $j$. The recurrence is given by

$$V_{ij} = \max \left\{ \begin{array}{l} V_{i,j-1}, \\ V_{i+1,j}, \\ \max\limits_{i+1 \leq k < j-1} \left( V_{ik} + V_{k+1,j} \right), \\ v_{ij} + P_{i+1,j-1} \end{array} \right\}.$$

The last term is considered only when $v_{ij} > 0$.

If the optimal score for the entire alignment is zero, CMflash discards the motif. Otherwise, CMflash finally reconstructs the consensus secondary structure by traceback through the DP tables.

###### Updating the CM

CMflash next builds a new CM from the weighted multiple sequence alignment and the inferred consensus secondary structure using Infernal. To narrow the search space in the subsequent E-step, CMflash also constructs a profile hidden Markov model (HMM) from the same alignment using HMMER [6]. CMflash replaces the HMM's emission probabilities with those derived from an auxiliary CM built from the same alignment.

CMflash estimates the statistical parameters of the HMM score distributions only in the first iteration for each initial motif and reuses them in subsequent iterations (Section S2.4.3).

###### Stopping criteria and motif output

Let $Q_t$ denote the motif score at the $t$th E-step, with $Q_0 = 0$. CMflash discards the motif if CM construction fails at any M-step or if $Q_t$ is nonfinite or nonpositive. If $0 < Q_t \leq Q_{t-1}$, CMflash stops refinement and retains the previous output alignment.

If $Q_t > Q_{t-1}$, CMflash saves the current output alignment and stops refinement if

$$\frac{Q_t - Q_{t-1}}{Q_t} < \varepsilon.$$

If the relative improvement is at least $\varepsilon$, CMflash proceeds to the next M-step.

For each accepted motif, CMflash writes the output alignment from the first iteration attaining the highest $Q_t$ in Stockholm format. By default, CMflash outputs motifs in the order in which their seeds were selected. The `--yao-score` option ranks motifs in descending order of the Yao score, preserving seed order for ties and placing motifs with undefined scores last.

##### S1.4.4 External library settings and numerical constants

Table S4 summarizes the external library settings and numerical constants used for motif refinement. Let $R$ and $L_c$ denote the numbers of rows and consensus columns in the alignment, respectively.

**Table S4. Library settings and numerical constants for motif refinement**

| Item | Setting |
| --- | --- |
| Library versions | ViennaRNA RNAlib 2.7.2, Infernal 1.1.5, HMMER 3.4, and Easel 0.49 |
| Partition function | Turner 1999 parameters, $37\,^{\circ}\mathrm{C}$, `dangles=2`, `salt=1.021`, `compute_bpp=1`, `noLP=0`, `noGU=0`, `noGUclosure=0`, `special_hp=1`, `gquad=0`, `circ=0`, `logML=0` |
| Numerical rescaling | Multiplier $a_{\text{scale}} = 2$, maximum number of retries $J_{\max} = 4$ |
| CM search options | `--toponly -g --acyk --notrunc --noF6 --mxsize 4000` |
| CM background frequencies | 0.25 for each nucleotide |
| CM effective sequence count | 0.1 to $R$ |
| CM relative entropy | Lower bound $e_{\min} = 0.59$ bits per nucleotide and $B = 45$ bits |
| Initial filter HMM | Lower bound $e_{\min} = 0.38$ bits per match state, $B = 45$ bits |
| HMM calibration | 200 random sequences per scoring method |
| Calibration sequence lengths | 200 nt for local MSV and local Viterbi, 100 nt for local Forward, and $\max(100, 2L_c)$ nt for glocal Forward |
| Tail fractions for fitting | 0.055 for local Forward and 0.065 for glocal Forward |

If the partition function calculation fails because of numerical overflow, CMflash multiplies the scaling factor by $a_{\text{scale}}$ before each retry. If the calculation still fails after $J_{\max}$ retries, CMflash excludes that sequence from the calculation of $\bar{p}_{ij}$.

To determine the effective sequence count, CMflash uses the following target relative entropy for the CM and the initial filter HMM, with the respective values of $e_{\min}$ in Table S4.

$$\max\left\{e_{\min}, \frac{B - \log_2\left(2/[L_c(L_c+1)]\right)}{L_c}\right\}.$$

### S2 Optimizations in CMflash

I focused on accelerating candidate selection, the most time-consuming step in CMfinder. For a given hairpin class, CMflash generates up to $C_{\text{max}}$ candidates per input sequence. Therefore, with $N$ input sequences, there are at most $N(N-1)C_{\text{max}}^2/2$ candidate pairs from different sequences. Because CMfinder performs tree alignment for all candidate pairs that satisfy the length constraint, the computational cost of this step can grow quadratically with $N$. CMflash uses upper bounds to reduce the number of pairs that require exact scoring (Section S2.2). In addition, CMflash uses specialized tree alignment algorithms that exploit the structural constraints of one- and two-hairpin candidates to compute these scores efficiently (Section S2.3). I also optimized candidate generation and motif refinement, and implemented optional multi-threading.

#### S2.1 Acceleration of candidate generation

CMflash only considers candidate intervals of up to $L_{\text{max}} - 1$ nucleotides before trimming. To determine whether the free energy of an interval is a local minimum, CMflash also examines intervals extended by up to $r$ nucleotides at each end. Thus, with the default settings in Table S1, the maximum interval length required for candidate generation is

$$L_{\text{max}} - 1 + 2r = 99 + 2 \times 3 = 105 \text{ nt}.$$

The DP recurrences for these intervals do not depend on entries for longer intervals. I therefore modified ViennaRNA to restrict the MFE calculations to intervals up to this limit. In addition, unlike CMfinder, CMflash computes the DP tables once per input sequence and uses them to generate candidates for both $h = 1$ and $h = 2$.

#### S2.2 Reducing the number of tree alignments

##### S2.2.1 Upper bounds based on sequence alignment

Let $a$ and $b$ be candidates from different input sequences. CMflash lists the node labels of each candidate tree in postorder, and aligns the two resulting sequences using the same substitution and gap scores as in tree alignment. Let $U_{\text{post}}(a, b)$ denote the optimal global alignment score of these sequences. Similarly, let $U_{\text{pre}}(a, b)$ denote the corresponding optimal score for the two preorder sequences. Here, the optimal tree alignment score $S_{\text{tree}}(a, b)$ satisfies

$$S_{\text{tree}}(a, b) \leq \min\{U_{\text{post}}(a, b), U_{\text{pre}}(a, b)\}.$$

This is because every valid tree alignment preserves the relative order of matched nodes in both preorder and postorder, whereas the sequence alignment need not preserve ancestor–descendant relationships. Therefore, the score obtained by dividing each bound by $\sqrt{\ell_a \ell_b}$ becomes an upper bound on the normalized score $s(a, b)$.

###### S2.2.2 Pruning candidate pairs

For each pair of input sequences, CMflash first computes the normalized postorder bound for all candidate pairs that satisfy the length constraint. Pairs with bounds below $\tau$ are discarded, and the remaining pairs are processed in decreasing order of their bounds.

CMflash keeps track of the best match for each candidate in the other input sequence. For each candidate pair $(a, b)$, CMflash compares the postorder bound on $s(a, b)$ with the current best scores for $a$ and $b$. The pair is discarded if neither candidate can become the other's best match.

For each remaining pair of two-hairpin candidates, CMflash also computes the normalized preorder bound and repeats both pruning tests with the smaller of the two bounds. For single-hairpin candidates, CMflash uses only the postorder bound because preliminary tests showed that the additional computation increased overall runtime.

CMflash computes exact tree alignment scores only for pairs that pass the pruning tests.

###### S2.2.3 Simplifying initial motif construction

CMfinder constructs each initial motif by greedily adding candidates to a seed. At each step, CMfinder selects the candidate with the highest sum of alignment scores against all candidates already included in the motif. Each time a candidate is added to the motif, CMfinder updates the cumulative scores of all candidates in the remaining sequences. For each new seed, CMfinder recalculates these cumulative scores from scratch. In this procedure, even candidate pairs that are not the best matches in either direction can contribute to the cumulative scores and affect the selection of subsequent candidates. Therefore, CMfinder stores the alignment scores of all candidate pairs in addition to the best matches.

CMflash constructs each initial motif directly from the seed and its best match in each other input sequence (Section S1.2.4). This approach reduces runtime by avoiding repeated updates of cumulative scores and searches for the next candidate. Furthermore, because CMflash requires only the best matches, candidate pairs that cannot become best matches in either direction can be safely pruned. CMflash only needs to store the results of each best match. Consequently, the memory required for storing alignment scores decreases from $O(N^2 C_{\max}^2)$ to $O(N^2 C_{\max})$. Preliminary experiments indicate that this reduction is a major contributor to the lower peak memory usage of CMflash compared with CMfinder.

##### S2.3 Efficient computation of exact tree alignment scores

###### S2.3.1 Omitting traceback during candidate selection

CMfinder performs traceback after each tree alignment to identify the matched nodes. However, because candidate selection requires only the optimal score, CMflash omits traceback at this stage. CMflash uses the general algorithm with traceback only for the construction of the initial multiple sequence alignments.

##### S2.3.2 Reformulation of the alignment score

To avoid repeated additions of gap scores in the DP recurrences, I reformulated the tree alignment score as follows. Let $B(a, b)$ be the sum of the gap scores for all nodes in the trees of candidates $a$ and $b$. Matching node $i$ to node $j$ replaces two gap scores with one substitution score. The resulting gain is

$$\Delta(i, j) = \sigma(x_i, y_j) - \sigma(x_i, \emptyset) - \sigma(\emptyset, y_j).$$

The optimal tree alignment score is therefore

$$S_{\text{tree}}(a, b) = B(a, b) + \max_{\mathcal{A}} \sum_{(i,j) \in \mathcal{A}} \Delta(i, j),$$

where $\mathcal{A}$ ranges over the valid node mappings.

CMflash precomputes the sum of gap scores for each candidate and the gain for each combination of node labels. In the standard alignment, each interior DP cell requires three additions, one each for a match, an insertion, and a deletion. With this reformulation, only the match term requires an addition. CMflash applies this reformulation to both the upper bound calculations and the exact tree alignment algorithms. A similar optimization is used in MAFFT and MUSCLE [8, 9].

##### S2.3.3 Exact tree alignment of single- and two-hairpin candidates

To accelerate the computation of exact tree alignment scores, I developed two specialized DP algorithms, one for single-hairpin candidates and the other for two-hairpin candidates. Both algorithms can be described by a common DP recurrence.

Suppose that a base pair $u$ in candidate $a$ is matched to a base pair $p$ in candidate $b$. Let $M(u, p)$ denote the maximum gain from aligning the subtrees rooted at $u$ and $p$. Consider each path from $u$ to a hairpin loop enclosed by $u$. Along each path, consider only the first base pair $v$ after $u$ that is matched to a base pair $q$ in candidate $b$. Let $\mathcal{M}$ denote the set of these base-pair matches $(v, q)$ and let $k = |\mathcal{M}|$. Because all base pairs in a single-hairpin candidate are nested, $k$ is at most one. In a two-hairpin candidate, $k$ can be as large as two, with one match in each branch.

For each $(v, q) \in \mathcal{M}$, CMflash treats the alignment of the two subtrees rooted at the matched base-pair nodes $v$ and $q$ as a separate DP subproblem. CMflash aligns the remaining unpaired nucleotides as follows.

- $k = 0$. CMflash aligns all unpaired nucleotides enclosed by $u$ and $p$ as a single pair of sequences.
- $k = 1$. CMflash performs two independent sequence alignments of the remaining unpaired nucleotides, one on the $5'$ side and the other on the $3'$ side of the matched subtrees.
- $k = 2$. CMflash performs three independent sequence alignments of the remaining unpaired nucleotides, one on the $5'$ side of the first matched subtree, one between the two matched subtrees, and one on the $3'$ side of the second matched subtree.

Because tree alignment preserves the left-to-right order of nodes, unpaired nucleotides in each segment can be matched only to those in the corresponding segment of the other candidate. Both nucleotides of each unmatched base pair are treated as gaps and excluded from these segments.

Let $X_0, \ldots, X_k$ and $Y_0, \ldots, Y_k$ denote the $k + 1$ segments of unpaired nucleotides in $5'$-to-$3'$ order in candidates $a$ and $b$, respectively. Let $W(X, Y)$ denote the maximum gain from a sequence alignment of $X$ and $Y$.

The DP recurrence is

$$M(u, p) = \Delta(u, p) + \max_{\mathcal{M}} \left\{ \sum_{(v,q) \in \mathcal{M}} M(v, q) + \sum_{t=0}^{k} W(X_t, Y_t) \right\}.$$

The maximum is taken over all valid choices of $\mathcal{M}$, including the empty set. For $k = 2$, one match must connect the left branches of the two candidates and the other must connect the right branches.

For the virtual roots $r_a$ and $r_b$, CMflash applies the same recurrence with $\Delta(r_a, r_b) = 0$. The optimal tree alignment score is therefore

$$S_{\text{tree}}(a, b) = B(a, b) + M(r_a, r_b).$$

##### S2.3.4 Reusing alignment scores for stacked base pairs

A stack consists of consecutive base pairs with no internal loops or bulges between them. All unpaired nucleotides enclosed by any base pair in the stack lie inside the innermost base pair. Thus, every base pair in the stack encloses exactly the same sequence of unpaired nucleotides.

Suppose that a base pair $u$ in candidate $a$ is matched to a base pair $p$ in candidate $b$. As an example, consider a stack of three base pairs inside $u$ and a stack of four base pairs inside $p$. There are 12 possible choices for the next base-pair match $(v, q)$ between these stacks. Although $\Delta(v, q)$ may differ among these choices, the sequences of unpaired nucleotides between $u$ and $v$ and between $p$ and $q$ remain unchanged. CMflash therefore computes each $W$ term only once for all 12 choices of $(v, q)$ and stores only the maximum of the 12 values of $M(v, q)$. This maximum can be reused for any outer match that encloses both stacks. For example, if each of the two branches allows 12 such matches, CMflash can independently select the maximum for each branch and avoid evaluating all $12 \times 12 = 144$ combinations.

For single-hairpin candidates, CMflash also reuses partial alignment scores across different stacks. Consider a fixed outer match $(u, p)$ and the possible choices of the next match $(v, q)$.

For example, suppose that the sequence of unpaired nucleotides on the $5'$ side between $u$ and $v$ is AC when $v$ belongs to one stack and ACU when $v$ belongs to another stack closer to the hairpin loop. Similarly, suppose that the corresponding sequences in candidate $b$ are G and GA. A single DP table for aligning ACU with GA contains all four alignment scores, $W(\text{AC}, \text{G})$, $W(\text{AC}, \text{GA})$, $W(\text{ACU}, \text{G})$, and $W(\text{ACU}, \text{GA})$, because the shorter sequences are prefixes of the longer ones. The same property holds for the $3'$ side if CMflash reads both sequences in reverse order. Thus, for a fixed outer match $(u, p)$, CMflash computes all $W$ terms for all possible choices of $(v, q)$ using only two sequence alignment DP tables, one for each side.

##### S2.3.5 Implementation details

To avoid unnecessary sequence alignments, CMflash uses the upper bound

$$W(X, Y) \leq \min(|X|, |Y|)\Delta_{\max},$$

where $\Delta_{\max}$ is the maximum gain from matching two unpaired nucleotides. CMflash skips the remaining sequence alignments if the gain already computed plus their upper bounds cannot exceed the current best gain.

CMflash applies single instruction, multiple data (SIMD) to the computation of the postorder and preorder bounds, the alignment of unpaired nucleotides in both hairpin classes, and the alignment of base-pair nodes in single-hairpin candidates.

#### S2.4 Acceleration of motif refinement

##### S2.4.1 E-step

CMflash retains a hit $h$ only if its weight $w_h$ is at least $w_{\min}$. The corresponding lower bound on the bit score $b_h$ is

$$b_h \geq \log_2\left(\frac{(1-\pi)w_{\min}}{\pi(1-w_{\min})}\right).$$

For $\pi = 10^{-5}$ and $w_{\min} = 0.01$, the minimum score is approximately 9.98027 bits. I therefore set the reporting threshold $T$ in Infernal to 9.98 bits.

For each hit, CMfinder uses Infernal to compute a CYK alignment and posterior probabilities that quantify the alignment confidence. However, because CMfinder does not use these probabilities during refinement, I modified Infernal 1.1.5 to skip their calculation.

##### S2.4.2 M-step

CMfinder recalculates base-pairing probabilities in each M-step, even when those for the same RNA sequence have already been calculated. To avoid repeated calculations, CMflash caches the base-pairing probabilities for each sequence.

During CM construction, Infernal adjusts the effective sequence count to achieve a target mean relative entropy. For each trial value of the effective sequence count, Infernal recalculates all emission and transition probabilities, although only the emission probabilities of match states are needed to calculate the mean relative entropy. CMflash therefore recalculates only these emission probabilities during the search and estimates the full set of CM parameters after the effective sequence count has been determined.

##### S2.4.3 Reducing the cost of HMM calibration

In CMfinder, HMMER calibrates the profile HMM by estimating the distribution of scores for random sequences. Infernal then replaces the emission probabilities with those derived from an auxiliary CM and recalibrates the HMM. Because the first calibration results are discarded, I modified HMMER 3.4 to skip the first calibration.

CMflash calibrates the HMM only in the first M-step for each seed, after the emission probabilities have been replaced. In subsequent M-steps, to reduce computation time, CMflash rebuilds the HMM from the updated alignment but reuses the calibration parameters from the first M-step.

##### S2.5 Multithreading

CMflash uses OpenMP for optional multithreading. The number of threads can be specified using the command-line option -t.

During candidate generation, each thread processes one input sequence for both hairpin classes. During candidate selection, CMflash distributes pairs of input sequences among threads. In each round of seed selection, CMflash computes the seed scores of the remaining candidates in parallel. The rounds proceed sequentially because the overlap penalties depend on the motifs selected in previous rounds. CMflash constructs the initial alignments sequentially and then refines different motifs in parallel. For each motif, a single thread alternates between the M-step and the E-step. With two hairpin classes and at most $M_{\max}$ initial motifs per class, CMflash can refine up to $2M_{\max}$ motifs concurrently.
